# Cardiomyocyte Delivery of a C-terminal End Peptide of Cardiac Troponin I to Selectively Increase Lusitropy

**DOI:** 10.64898/2026.12.20.775660

**Authors:** Qiaobin Li, J.-P. Jin

**Affiliations:** Department of Physiology and Biophysics, University of Illinois at Chicago, Chicago, Illinois 60612, USA

**Keywords:** Cardiac troponin I, Cardiomyocyte, Myocardial relaxation, Treatment of diastolic heart failure

## Abstract

**Background:** Troponin I (TnI) plays a crucial role in cardiac muscle relaxation and diastolic function of the heart. A peptide derived from the conserved C-terminal end 27 amino acids segment of cardiac TnI (cTnI-C27) has been shown to reduce myofilament Ca^2+^-sensitivity in isometric contraction of skinned muscle fibers.

**Methods:** To investigate its effects on contractile kinetics of cardiomyocytes, we designed a cardiac-targeted membrane-penetrating fusion peptide (CTP-TAT-C27) and expressed it in *E. coli* in the form of Zn(II)-binding-small ubiquitin-like modifier-fusion protein followed by effective purification and peptide isolation. Purified CTP-TAT-C27 peptide was delivered into isolated adult mouse cardiomyocytes for contractility studies.

**Results:** CTP-TAT-C27 increased cardiomyocyte relaxation and contractile velocities and shortening amplitude with significant shortening of the relaxation time and twitch duration. Consistent with enhanced lusitropy, CTP-TAT-C27 treatment also increased resting sarcomere length. CTP-TAT-C27 and isoproterenol had no additive effects. Transgenic mouse cardiomyocytes expressing N-terminally truncated cTnI (cTnI-ND) showed higher relaxation velocity and shorter twitch duration than wild type (WT) control, to which CTP-TAT-C27 had no additive effect. The CTP-TAT delivery tag had no significant effect on cardiomyocyte contractility.

**Conclusions:** The partially overlapped effects of cTnI-C27 peptide and N-terminal regulation of cTnI on diastolic kinetics suggest their targeting of a common effector mechanism. The functional feature that CTP-TAT-C27 increases relaxation without reducing contraction while significantly shortens the twitch duration of cardiomyocyte is plausible for improving ventricular filling and utilizing Frank-Starling potential of the heart for a targeted treatment of diastolic heart failure.

## 1. Introduction

Contractility of cardiac muscle is the primary driver of cardiac function. The rhythmic cardiac pumping requires not only a sufficient force production during systole but also a proper relaxation during diastole to allow sufficient chamber filling. Heart failure due to insufficient cardiac pumping is a major medical challenge in need of effective treatments, which is more pressing for heart failure with preserved ejection fraction (HFpEF) accounting for approximately half of all heart failure cases and lacks targeted treatment ^1^.

In patients with HFpEF, impaired cardiac muscle relaxation and increased ventricular stiffness led to elevated ventricular filling pressure and reduced stroke volume^2^. Faster myocardial relaxation also allows more time to further increase ventricular filling and the subsequent contraction by Frank-Starling mechanism. Despite continuing effort in improving the management of HFpEF, therapeutic strategies that directly and selectively improve cardiac muscle relaxation remain unavailable.

The actomyosin ATPase cross bridge-driven cardiac muscle contraction and relaxation is regulated by cytosolic [Ca^2+^] via the troponin complex in sarcomeric thin filament^3,4^. The troponin complex consists of three protein subunits: the Ca^2+^-binding receptor troponin C (TnC), the inhibitory subunit troponin I (TnI), and the tropomyosin-binding subunit troponin T (TnT) ^5^. During cardiac muscle contraction, rise of cytosolic Ca^2+^ binds TnC to induce a series of conformational changes in TnC, TnI, TnT and tropomyosin to remove the block of actin-myosin interaction and activate myosin ATPase and cross bridge cycling. When cytosolic [Ca^2+^] decreases, the blocking resumes to relax the sarcomere ^6^.

TnI plays a direct role in cardiac muscle relaxation. We previously found a restrictive truncation of cardiac TnI (cTnI) in rat hearts to selectively remove the adult heart-specific N-terminal extension^7^ as an adaptation to reduced blood volume in simulated microgravity^8^. The N-terminal deleted cTnI (cTnI-ND) compensates lusitropic function ^9^ and enhances Frank-Starling response of mouse heart by increasing myofilament sensitivity to passive tension^10^. We previously found that the conserved C-terminal end segment of cTnI is a Ca^2+^-regulated mobile domain in troponin complex ^11^. Mutations in this segment cause restrictive cardiomyopathy with impaired ventricular relaxation and filling ^12,13^, which can be alleviated by cTnI-ND^14^. These observations implicate a role of the C-terminal end segment as an effector of cTnI-ND’s function in increasing myocardial lusitropy.

Our studies further showed that the C-terminal end 27 amino acids peptide (cTnI-C27) retains physiologically folded conformation and functionality in isolation from cTnI backbone ^15^. Steady state contractility studies of skinned cardiac muscle strips showed that the presence of cTnI-C27 peptide reduces myofilament Ca^2+^-sensitivity without decreasing maximum force production ^16^. These properties demonstrate that cTnI-C27 peptide can potentially function as a novel reagent for a targeted improvement of cardiac muscle relaxation with a unique benefit of reducing myofilament Ca^2+^-sensitivity without decreasing force production.

The rhythmic myocardial contraction and relaxation cycle is a dynamic process. To develop cTnI-C27 peptide into a pharmacological reagent for the treatment of HFpEF requires testing in a physiologically dynamic system such as beating cardiomyocytes. In the present study, we designed and prepared a cardiac-targeting (CTP) ^17^ and membrane penetrating (TAT) ^18^ cTnI-C27 chimeric peptide for delivering into isolated adult mouse cardiomyocytes to study the effect on contractile and relaxation parameters. The results showed that the CTP-TAT-C27 peptide increased relaxation and contractile velocities and shortening amplitude with significant shortening of the relaxation time and twitch duration whereas the CTP-TAT delivery tag had no significant effect on cardiomyocyte contractility. The functional feature that CTP-TAT-C27 peptide increases relaxation without reducing contraction while significantly shortens twitch duration of cardiomyocyte is plausible for improving ventricular filling as a targeted treatment of cardiac diastolic dysfunction.

## 2. Materials and Methods

### 2.1. Design of CTP-TAT-C27 Peptide and Fusion Protein Expression Construct

The size of CTP-TAT-C27 peptide is longer than 50 amino acids, not suitable for cost-efficient chemical synthesis. Its relatively small size also makes for high level bacterial expression and purification difficulty (our unpublished results). Therefore, we designed a fusion protein bacterial expression construct containing a Tx3 transition metal binding tag^19^ for Zn(II)-affinity purification^20^, a small ubiquitin-like modifier (SUMO)^21^ segment for stability and solubility during expression and purification with an enzymatic cleavage site^15,21^ to release the CTP-TAT-C27 peptide leaving no extra amino acid at the N-terminus. cDNA encoding the Tx3-SUMO-CTP-TAT-C27 fusion protein was commercially synthesized and cloned into pET17b expression plasmid constructed (Fig. 1A).

**Figure 1.**
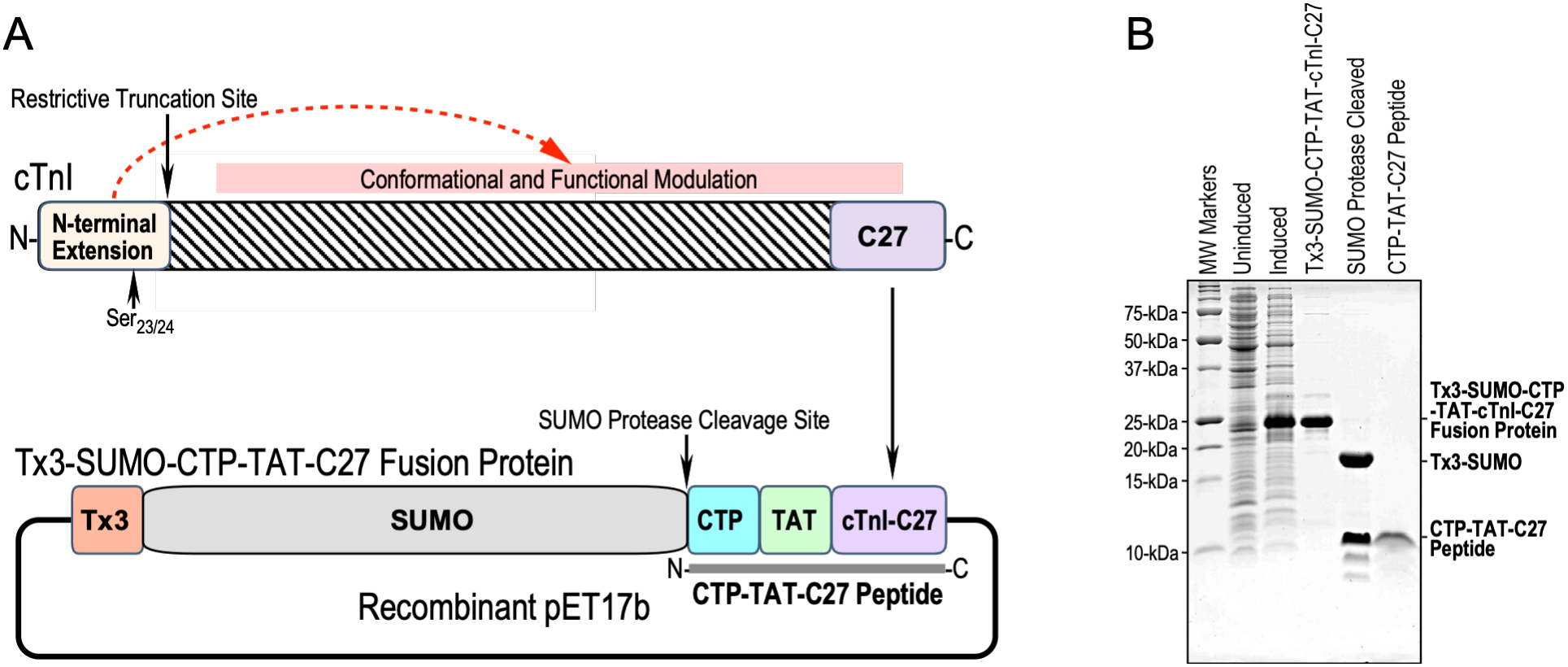
Design of CTP-TAT-C27 peptide and recombinant expression plasmid to express Tx3-SUMO-CTP-TAT-cTnI-C27 fusion protein followed by one-step purification and enzymatic isolation of the CTP-TAT-C27 peptide. (A) Design of the cardiac targeting and membrane-penetrating human cTnI C-terminal 27 amino acids peptide CTP-TAT-C27 which is an inhibitory functional domain modulated by PKA phosphorylation or restrictive proteolytic deletion of the N-terminal extension of cTnI. cDNA encoding the Tx3-SUMO-CTP-TAT-cTnI-C27 fusion protein was synthesized and inserted into recombinant pET17b expression plasmid for bacterial expression driven by T7 promoter. (B) SDS-PAGE analysis showed a high-level expression of Tx3-SUMO-CTP-TAT-cTnI-C27 fusion protein in *E. coli* cultured at 37°C upon IPTG induction. Tx3-SUMO-CTP-TAT-cTnI-C27 fusion protein purified using Zn(II) affinity column was effectively cleaved using Tx3-SUMO protease to release the CTP-TAT-C27 peptide which was harvested by another round of Zn(II) affinity chromatography to absorb the Tx3–SUMO tag, any uncleaved Tx3-SUMO-CTP-TAT-cTnI-C27 fusion protein and Tx3-SUMO protease. MW, molecular weight.

### 2.2. Expression and Purification of CTP-TAT-C27 peptide

The recombinant pET17b plasmid encoding Tx3-SUMO-CTP-TAT-C27 fusion protein was used to transform competent *E. coli* BL21(DE3)pLysS cells. The transformed bacterial cells were cultured in 2xTY medium containing 100 mg/L ampicillin and 12.5 mg/L chloramphenicol at 37°C with vigorous shaking. When the culture reached optical density at 600 nm (OD_600_) of ∼0.6, protein expression was induced by the addition of isopropyl β-D-1-thiogalactopyranoside to 0.1 mM and the culture was continued for 3 hrs.

The induced bacterial cells were harvested by centrifugation in a Beckman JA8 rotor at 8000 rpm at 4°C for 10 min and resuspended in a lysis buffer containing 50 mM Tris-HCl (pH 8.0) and 15mM β-mercaptoethanol. Following the lysis with three passes in a French press, the bacterial lysate was centrifuged in a Beckman JA14 rotor at 12,000 rpm at 4°C for 30 minutes to remove cell debris and insoluble proteins. The supernatant containing the soluble Tx3-SUMO-CTP-TAT-C27 fusion protein was collected for Zn(II) affinity chromatography ^20^.

A Zn(II) affinity chromatography column of 10 mL bed volume was prepared with the following sequential flow steps: 10 mL of 10 mM EDTA in 1 M KCl, 10 mL of deionized water, 10 mL of 0.1 M sodium acetate (pH 4.0), 10 mL of 0.1 M ZnCl_2_ in 0.1 M sodium acetate (pH 4.0), 10 mL of 0.1 M sodium acetate (pH 4.0), 10 mL of deionized water, 10 mL of 0.1 M sodium phosphate buffer (pH 7.4), and 10 mL of 20 mM phosphate buffer (pH 7.4) containing 100 mM KCl (the Column Buffer).

The pH of the bacterial lysate supernatant was adjusted to 8.0 with NaOH. Reclarified by centrifugation in a Beckman JA14 rotor at 13,000 rpm at 4°C for 30 min, the sample was loaded to the Zn(II) column followed by washing with 5 column volumes of Column Buffer containing 2 mM imidazole to remove unbound and weakly bound proteins. The column was then eluted with Column Buffer containing 10 mM to 100 mM step-gradient of imidazole, 10 mL each. Fractions containing Tx3-SUMO-CTP-TAT-C27 fusion protein were identified by SDS-polyacrylamide gel electrophoresis (SDS-PAGE) and collected to dialyze against 1 L of deionized water for 3 changes before lyophilization.

The lyophilized Tx3-SUMO-CTP-TAT-C27 fusion protein was redissolved in a minimal volume of SUMO cleavage buffer consisting of 250 mM NaCl, 250 mM sucrose, 2 mM DTT, and 40 mM Tris-HCl, pH 7.5. Tx3-tagged SUMO protease ^15^ was added at the molar ratio of 1:200 (protease:fusion protein). After incubation at 4°C overnight, the cleavage product was loaded onto a freshly equilibrated Zn(II) affinity column to absorb the Tx3-SUMO tag, any uncleaved fusion protein and the Tx3-SUMO protease. CTP-TAT-HcTnI-C27 peptide in the flowthrough was collected, verified on Tris-Tricine small pore SDS-gel and lyophilized.

### 2.3. Tris-Tricine Small Pore SDS-PAGE

To assess the expression and purity of the CTP-TAT-C27 peptide, 15% Tris-Tricine SDS-gel with acrylamide:bis-acrylamide ratio of 29:1 cast in Bio-Rad mini-gel format (0.75 mm thickness), was performed as previously described ^22,23^. The samples were prepared in SDS-gel sample buffer containing 2% SDS and 1% β-mercaptoethanol, heated at 80°C for 5 min, and clarified by centrifugation in a microcentrifuge at 13,000 rpm for 5 min before loading. Electrophoresis was run at constant current of 30 mA per gel. The cathode buffer consisted of 0.1 M Tris-HCl, pH 8.25, 0.1 M Tricine, 0.1% SDS. The anode buffer contained 0.2 M Tris-HCl, pH 8.9. Following electrophoresis, the gel was stained with Coomassie Brilliant Blue R-250, destained with 10% acetic acid, and scanned for image documentation.

### 2.4. Isolation of Adult Mouse Cardiomyocytes

All animal care and experimental procedures were approved by the University of Illinois at Chicago Institutional Animal Care and Use Committee (ACC) and were performed in accordance with the National Institutes of Health *Guide for the Care and Use of Laboratory Animals*.

Ventricular cardiomyocytes were isolated from adult wild type (WT) C57BL/6 mice and cTnI-ND transgenic mice on C57BL/6 background ^9^ using a Langendorff perfusion method ^24^. Mice were treated with i.p. injection of 100 units heparin 20 minutes before anesthesia with isoflurane inhalation. The heart was rapidly excised, cannulated via the aorta, and mounted onto a Langendorff perfusion system. The heart was first perfused at a constant flow rate of 2.5 mL/min with a perfusion buffer containing 120 mM NaCl, 5.4 mM KCl, 1.2 mM MgSO_4_, 1.2 mM NaH_2_PO_4_, 5.6 mM glucose, 20 mM NaHCO_3_, 5 mM taurine, and 10 mM sodium pyruvate aerated with 95% O_2_ and 5% CO_2_ at 37°C to wash out blood. The perfusion was then switched to a digestion solution (50 mL perfusion buffer supplemented with 2.5 mg of Liberase TH (Roche)) at 37°C at flow rate of 2.5 mL/min for 15-20 min until the heart appeared pale and flaccid.

The heart was then removed from the apparatus, and the left ventricle was separated from the heart. The left ventricular tissue was gently dissociated with a transfer pipette in a 60 mm cell culture dish containing 10 mL of enzyme stopping buffer (perfusion buffer supplemented with 2.5% fetal bovine serum). The cell suspension was filtered through a 100 µm nylon mesh and allowed to settle by gravity in a 15 mL conical tube for 10 minutes. The supernatant was removed, and the cell pellet was gently resuspended in 12 mL of fresh stopping buffer. Ca^2+^ concentration in the cell suspension was slowly restored to 1.8 mM over 30 min by 6 dropwise additions of 100 mM CaCl_2_ stock solution without stirring. The isolated cardiomyocytes were then used for functional experiments within 3 hs.

### 2.5. CTP-TAT-C27 Peptide Treatment of Cardiomyocytes and Contractility Measurement

The cardiomyocytes were allowed to sediment by gravity, and ∼90% of the supernatant was carefully removed using a transfer pipet. Contractility buffer containing 132 mM NaCl, 4.8 mM KCl, 1.2 mM MgCl_2_, 10 mM 4-(2-Hydroxyethyl)-1-piperazineethanesulfonic acid (HEPES, pH 7.4), 15 mM glucose, 2 mM sodium pyruvate, and 1.8 mM CaCl_2_ was slowly added to avoid disturbing the sedimented cells. This step was repeated twice in 1-2 min intervals to get a near complete buffer replacement. After gently resuspending the cells, a 4 mL aliquot of the cardiomyocyte suspension was transferred into a 10 mL glass vial to incubate with 10 µM of CTP-TAT-HcTnI-C27 peptide at room temperature for 30 minutes before contractility measurements. Another aliquot of cardiomyocytes was processed in parallel by adding an equivalent volume of peptide-free buffer as untreated control.

The cardiomyocytes were then loaded into a 0.5 mL perfusion chamber equipped with a heating adapter and a feedback-controlled temperature regulation system mounted on the stage of a Zeiss Observer A1 inverted microscope. Once the cardiomyocytes had settled, the chamber was continuously perfused with oxygenated contractility buffer at a constant flow rate of 1 mL/min. The temperature in the chamber was maintained at 36.5-37°C throughout the contractility measurements.

Rod-shaped cardiomyocytes with stable resting sarcomere length, clear sarcomeric striations, sharp cell edges and regular contractions in response to electrical stimulation were selected for contractility analysis. Contractions were induced via electrical field stimulation using a MyoPacer field stimulator (IonOptix, Milton, MA, USA), delivering 10 V pulses with a duration of 4 ms. Frequency-dependent response was evaluated at 0.5, 2, and 5 Hz stimulations and functional measurements were primarily conducted at 5 Hz to mimic a near physiological heart rate of anesthetized mouse. Sarcomere shortening and re-lengthening were recorded at a sampling rate of 1000 Hz using a MyoCam-S3 high-speed camera and IonWizard software (IonOptix).

At each stimulation frequency, 5 segments of the recording of at least 10 continuous stable contractions each were selected to obtain average data. Contractile parameters, including shortening amplitude calculated as a percentage of the resting sarcomere length, maximum contractile velocity (−dL/dt), maximum relaxation velocity (+dL/dt), time to 75% relaxation (TR75) and twitch duration measured from the onset of contraction to 90% relaxation, were analyzed using IonWizard software. Cardiomyocytes from three mice with at least five cells each were analyzed per experimental condition.

A CTP-TAT peptide was chemically synthesized using a commercial service at 95% purity (Peptide 2.0) for use as the delivery tag control in the cardiomyocyte contractility studies.

### 2.6. Measurement of Resting Sarcomere Length

Resting sarcomere length was measured under five experimental conditions: Ca^2+^-free (before Ca^2+^ restoration), after restoration of Ca^2+^ to 1.8 mM, and after 30 min incubation with either 10 µM CTP-TAT-C27 peptide, 10 µM CTP-TAT control peptide or 10 mM 2,3-butanedione monoxime (BDM). Images of cardiomyocytes were acquired using on a Zeiss Observer A1 inverted microscope with 40x objective lens. Sarcomere length was measured using ImageJ software (National Institutes of Health, Bethesda, MD, USA) calibrated with a stage micrometer. For each measurement, the total length of 20 consecutive sarcomeres was measured to determine the average resting sarcomere length. At least 5 areas containing at least 5 suitable cardiomyocytes each were imaged to summarize data for each experimental group.

### 2.7. β-Adrenergic Stimulation of Cardiomyocytes

After collecting baseline contractility data, untreated and CTP-TAT-C27 peptide-treated cardiomyocytes were sequentially perfused with 3 nM, 10 nM and then 30 nM isoproterenol (ISO) in contractility buffer. Contractility measurements were carried out 5 Hz stimulation. For the peptide-treated group, CTP-TAT-cTnI-C27 peptide was maintained at a 10 μM in the contractility buffer throughout entire experiment.

### 2.8. Statistical Analysis

Contractility data were analyzed using IonWizard software (IonOptix). Statistical comparisons between treatment and control groups were performed using unpaired Student’s t-test. Results are presented as mean ± SD.

## 3. Results

### 3.1. Expression and Purification of CTP-TAT-C27 Peptide

The Tx3 tag constructed in the N-terminus of the Tx3-SUMO-CTP-TAT-C27 fusion protein (Fig. 1A) provides high affinity specific binding of immobilized transition metal ions for one-step purification of the recombinant proteins using Zn(II) affinity chromatography ^15,20^. The recombinant Tx3-SUMO-CTP-TAT-cTnI-C27 fusion protein design successfully produced a high-level expression in *E. coli* culture upon IPTG induction at 37°C with the fusion protein in the soluble fraction of the bacterial lysate (Fig. 1B). The use of Tx3 tag yielded a high efficiency one-step purification of the fusion protein using Zn(II) affinity chromatography (Fig. 1B). Tx3-SUMO protease cleavage effectively removed the Tx3-SUMO tag with zero residue left at the N-terminus of CTP-TAT-C27 peptide ^15,21^. The strategy of running the SUMO protease digestion mix through a second-round Zn(II) affinity chromatography effectively removed the Tx3-SUMO tag and Tx3-SUMO protease, and any uncleaved CTP-TAT-cTnI-C27 fusion protein to obtain purified CTP-TAT-C27 peptide in the column flowthrough (Fig. 1B).

### 3.2. CTP-TAT-C27 Peptide Increases Relaxation and Contractile Velocities and Shortening Amplitude of WT Cardiomyocytes in Concentration-Dependent Manner

Contractility measurements on isolated adult WT mouse cardiomyocytes at near physiological twitch frequency (5 Hz) after incubation with 1, 5, 10, or 20 µM CTP-TAT-C27 peptide showed concentration-dependent effects on increasing the maximum relaxation velocity, starting at 1 µM and plateaued at 10 µM (Fig. 2A), consistent with the primary function of TnI in regulating muscle relaxation ^3,4,25^. The maximum contractile velocity (Fig. 2B) and shortening amplitude (Fig. 2C) also increased but did not start until 5 µM, supporting the notion that they are secondary effects of the enhanced lusitropy.

**Figure 2.**
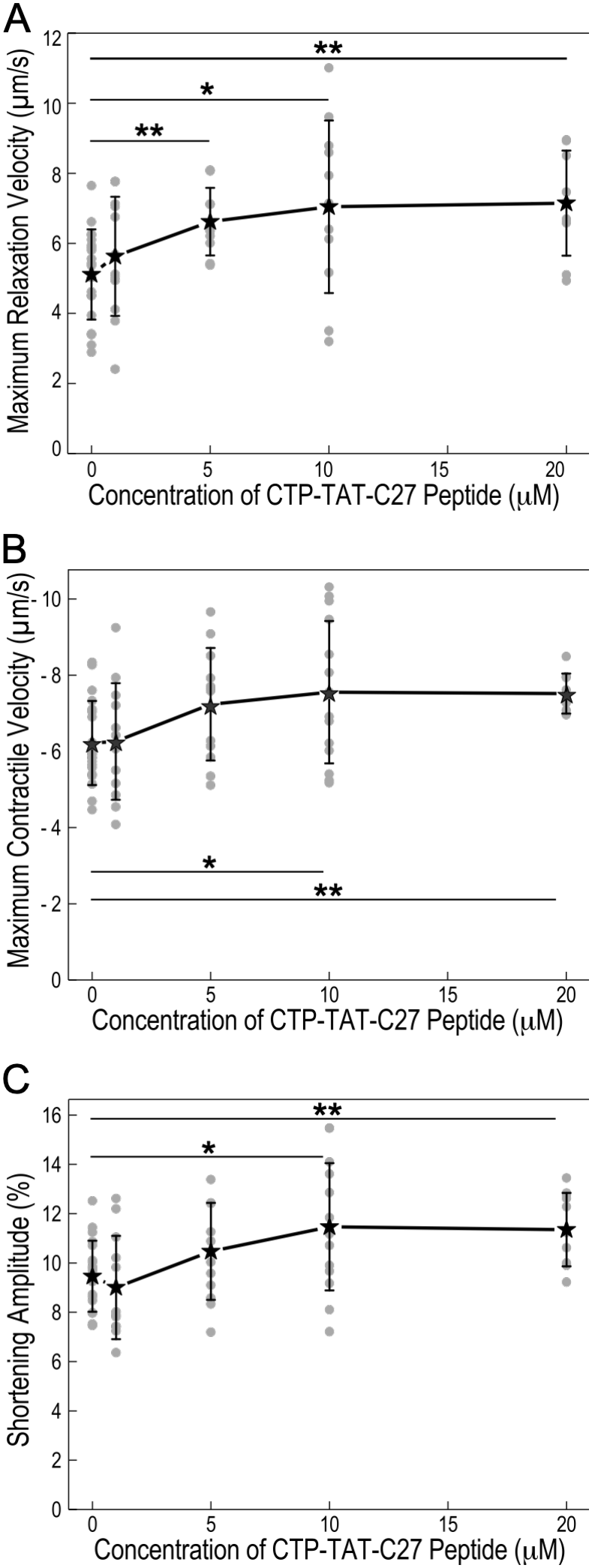
CTP-TAT-C27 peptide increases relaxation and contractile velocities and shortening amplitude of WT cardiomyocytes. Concentration-dependent effects of CTP-TAT-C27 peptide on maximum relaxation velocity (A), maximum contractile velocity (B) and shortening amplitude (C) of adult WT mouse cardiomyocytes were analyzed at 5 Hz stimulation. The effects of 0, 1, 5, 10, and 20 µM CTP-TAT-C27 treatments showed that the maximum relaxation velocity increased at 1 and 5 µM and plateaued at 10 µM. Similar concentration-dependent trends of effects were seen for the maximum contractile velocity and shortening amplitude but started later at 5 µM. The gray dots represent average data points from individual cardiomyocytes. Data are presented as mean ± SD. \**P* < 0.05 and \*\**P* < 0.01 vs. untreated control in Student’s t test.

### 3.3. CTP-TAT-C27 Peptide Shortens Twitch Duration of WT Cardiomyocytes

Representative sarcomere shortening traces of WT mouse cardiomyocytes paced at 5 Hz (Fig. 3A) showed that treatment with 10 µM CTP-TAT-C27 peptide resulted in a greater shortening amplitude with shorter twitch duration (Fig. 3B) in parallel with shorter time to 75% relaxation (TR75) (Fig. 3C), both in a concentration-dependent manner. It is worth noting that significant reductions in twitch duration and TR75 were seen at 1 µM CTP-TAT-C27 peptide treatment, whereas increases in maximum relaxation velocity were found at 5 µM and increases in maximum contractile velocity and shortening amplitude were observed at 10 µM (Fig. 2). These results support the effect of CTP-TAT-C27 peptide is primarily on enhancing lusitropy and the potent effect on shortening cardiomyocyte twitch duration provides a therapeutic advantage by increasing ventricular filling time at a given heart rate to increase the filling volume and cardiac output.

**Figure 3.**
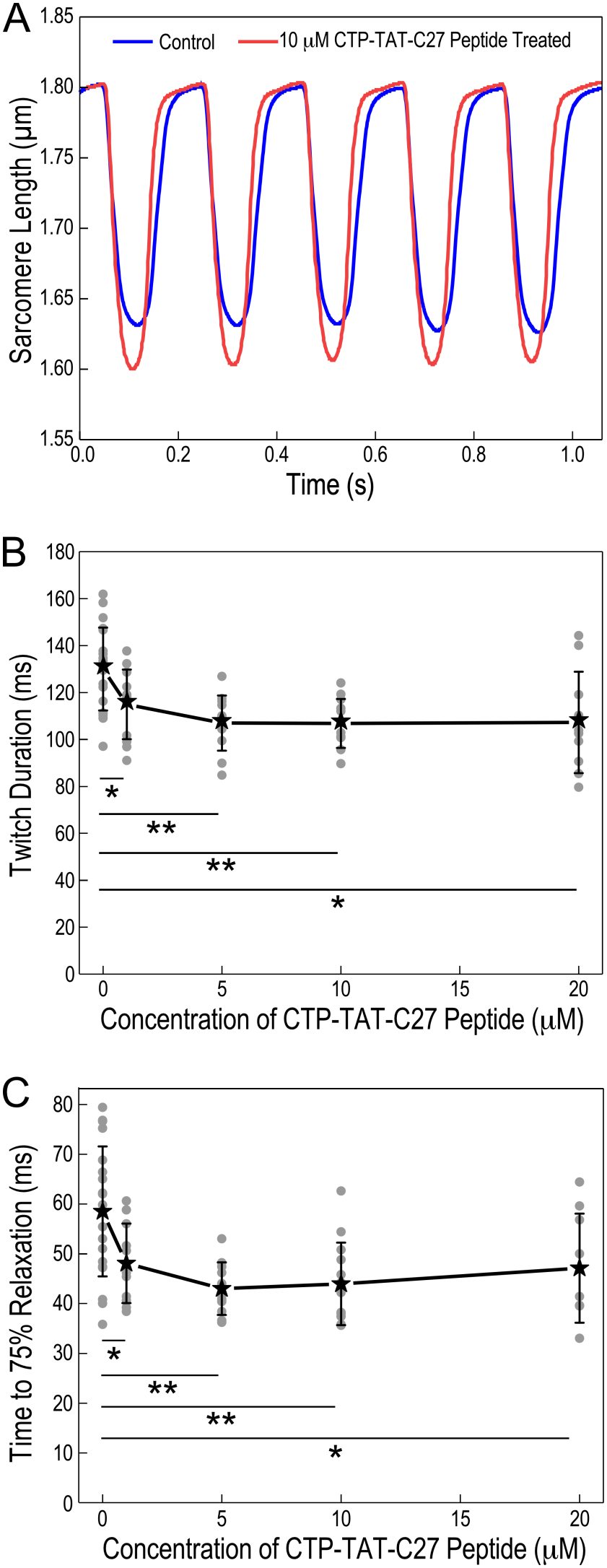
CTP-TAT-C27 peptide shortens twitch duration of WT cardiomyocytes. (A) Representative sarcomere shortening traces of WT mouse cardiomyocytes paced at 5 Hz without (blue) and with (red) 10 µM CTP-TAT-C27 peptide treatment. CTP-TAT-C27 peptide significantly shortened the twitch duration measured from the onset of the twitch to 90% relaxation (B) and the time to 75% relaxation (C) of WT mouse cardiomyocytes in concentration-dependent manner with the effects plateaued at 5 µM. Gray dots represent data points from individual cardiomyocytes. Data are presented as mean ± SD. \**P* < 0.05 and \*\**P* < 0.01 compared with untreated control in Student’s t test.

### 3.4. CTP-TAT-C27 Peptide Increases Sarcomere Length in Resting Cardiomyocytes

The resting sarcomere length was longer in WT mouse cardiomyocytes in Ca^2+^ free buffer in comparison to that in physiological [Ca^2+^] of 1.8 mM (Fig. 4A). Consistent with the role of Ca^2+^-dependent baseline activation of myofilaments in the resting tension of cardiac muscle ^26^, abolishing active tension with 10 mM BDM further increased the resting sarcomere length (Fig. 4A). Supporting its effect on increasing cardiomyocyte relaxation including lowering the level of resting myofilament activation, treatment with 10 µM CTP-TAT-C27 peptide significantly increased the resting sarcomere length in cardiomyocytes at physiological Ca^2+^ loading, a specific effect that was not produced by treatment with 10 µM CTP-TAT delivery tag control (Fig. 4A).

**Figure 4.**
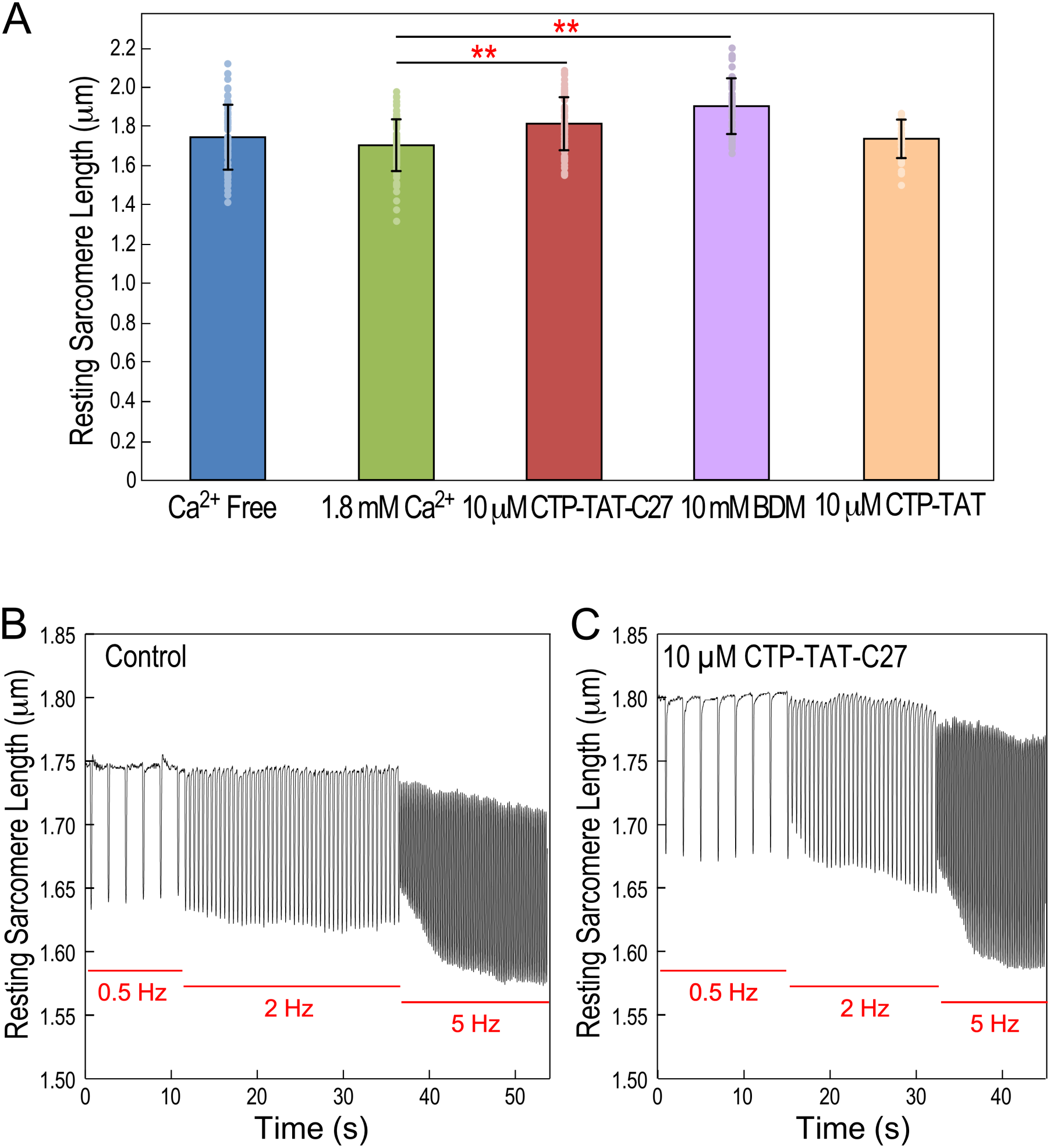
CTP-TAT-C27 peptide elongates resting sarcomere length in WT cardiomyocytes. (A) Resting sarcomere length of WT mouse cardiomyocytes was measured in Ca^2+^-free buffer, after Ca^2+^ restoration, and after treatment with 10 µM CTP-TAT-C27 peptide or CTP-TAT delivery tag control, or 10 mM BDM as a control of myosin motor-inactivated relaxation state. CTP-TAT-C27 peptide significantly increased the resting sarcomere length while the CTP-TAT delivery tag had no effect. The dots represent data from individual cardiomyocytes. Representative contractile traces of untreated (B) and 10 µM CTP-TAT-C27 peptide-treated (C) WT cardiomyocytes paced at 0.5, 2, and 5 Hz showed positive frequency responses in both groups. Data are presented as mean ± SD. \*\**P* < 0.01 vs the Ca²⁺-restored group in Student’s t test.

In addition to validating the preservation of physiological contractility of the isolated cardiomyocytes, positive frequency response of shortening amplitude was preserved in CTP-TAT-C27 peptide-treated cardiomyocytes, similar to that of the untreated control cells (Figs. 4B and 4C), further supporting its targeted effect on lusitropy.

### 3.5. Non-additive effect of CTP-TAT-C27 peptide and β-adrenergic stimulation on contractility of WT cardiomyocytes

β-adrenergic stimulation is known to increase myocardial lusitropy involving PKA-catalyzed Ser phosphorylation in the N-terminal extension of cTnI ^27^. Consistently, in the absence of CTP-TAT-C27 peptide isoproterenol increased maximum relaxation velocity, maximum contractile velocity and shortening amplitude with shortened twitch duration of mouse cardiomyocytes paced at 5 Hz in a concentration-dependent manner (Fig. 5). While in the absence of isoproterenol CTP-TAT-C27 peptide treatment of WT cardiomyocytes produced significantly higher maximum relaxation and contractile velocities and shortening amplitude (Fig. 2), and shorter twitch duration and relaxation time (Fig. 3), the effect of 10 µM CTP-TAT-C27 peptide gradually decreased when the concentration of isoproterenol increased and disappeared at 30 nM isoproterenol (Fig. 5). The results demonstrate that the effects of CTP-TAT-C27 peptide and β-adrenergic stimulation are non-additive (Fig. 5), indicating the utilization of common effector mechanisms.

**Figure 5.**
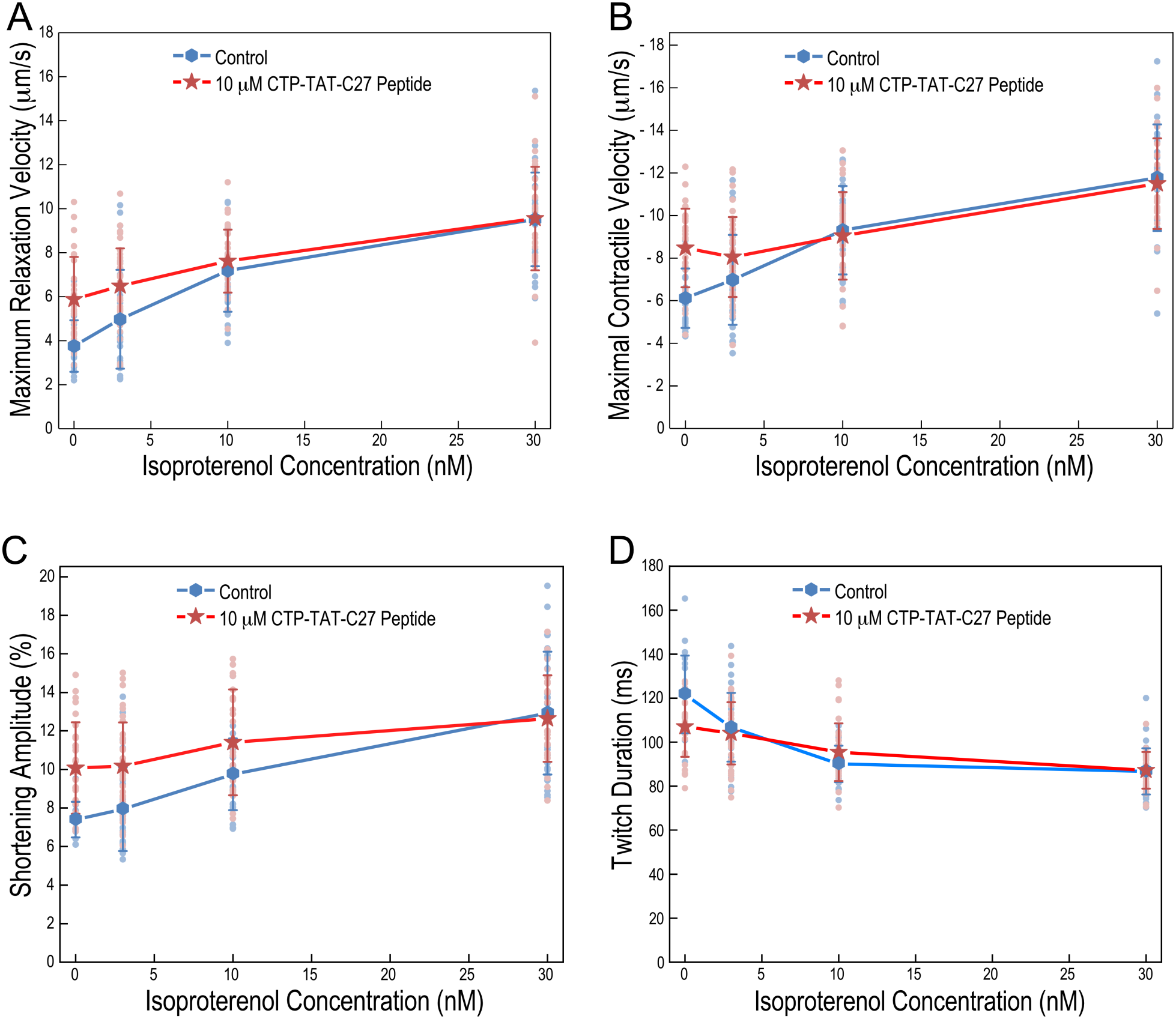
The effects of CTP-TAT-C27 peptide and β-adrenergic stimulation on WT cardiomyocyte contractility are non-additive. Paced at 5 Hz without CTP-TAT-C27 peptide treatment, isoproterenol produced the expected dose-dependent effects on increasing maximum relaxation velocity (A), maximum contractile velocity (B) and shortening amplitude (C), with decreased twitch duration (D) of WT mouse cardiomyocytes. The effect of 10 µM CTP-TAT-C27 peptide gradually decreased as the isoproterenol concentration increased and disappeared in 30 nM isoproterenol-treated cells, indicating the effects of the two treatments are non-additive, likely involving common downstream mechanisms. The dots represent data points from individual cardiomyocytes. Data are presented as mean ± SD.

### 3.6. CTP-TAT-C27 peptide and cTnI-ND have similar and mechanistically additive effects on enhancing lusitropy of cardiomyocytes

We previously demonstrated that cTnI-ND enhances myocardial lusitropy and Frank-Starling response of transgenic mouse heart ^9,10,28^ through overall conformational and functional modulations of the core structure of cTnI ^29^ including the C-terminal end C27 segment^14^. To determine whether the effects of CTP-TAT-C27 peptide are mechanistically in line with the cTnI-ND mechanism, the contractility of WT and cTnI-ND transgenic mouse cardiomyocytes was compared in the presence or absence of CTP-TAT-C27 peptide.

In the absence of CTP-TAT-C27 peptide, cTnI-ND cardiomyocytes paced at 5 Hz showed higher maximum relaxation velocity and shorter twitch duration than that of WT cardiomyocytes while maximum contractile velocity and shortening amplitude were not significantly different (Fig. 6). The results indicate that the functional changes produced by deleting the N-terminal extension of cTnI enhances diastolic function without significantly affecting systolic function.

**Figure 6.**
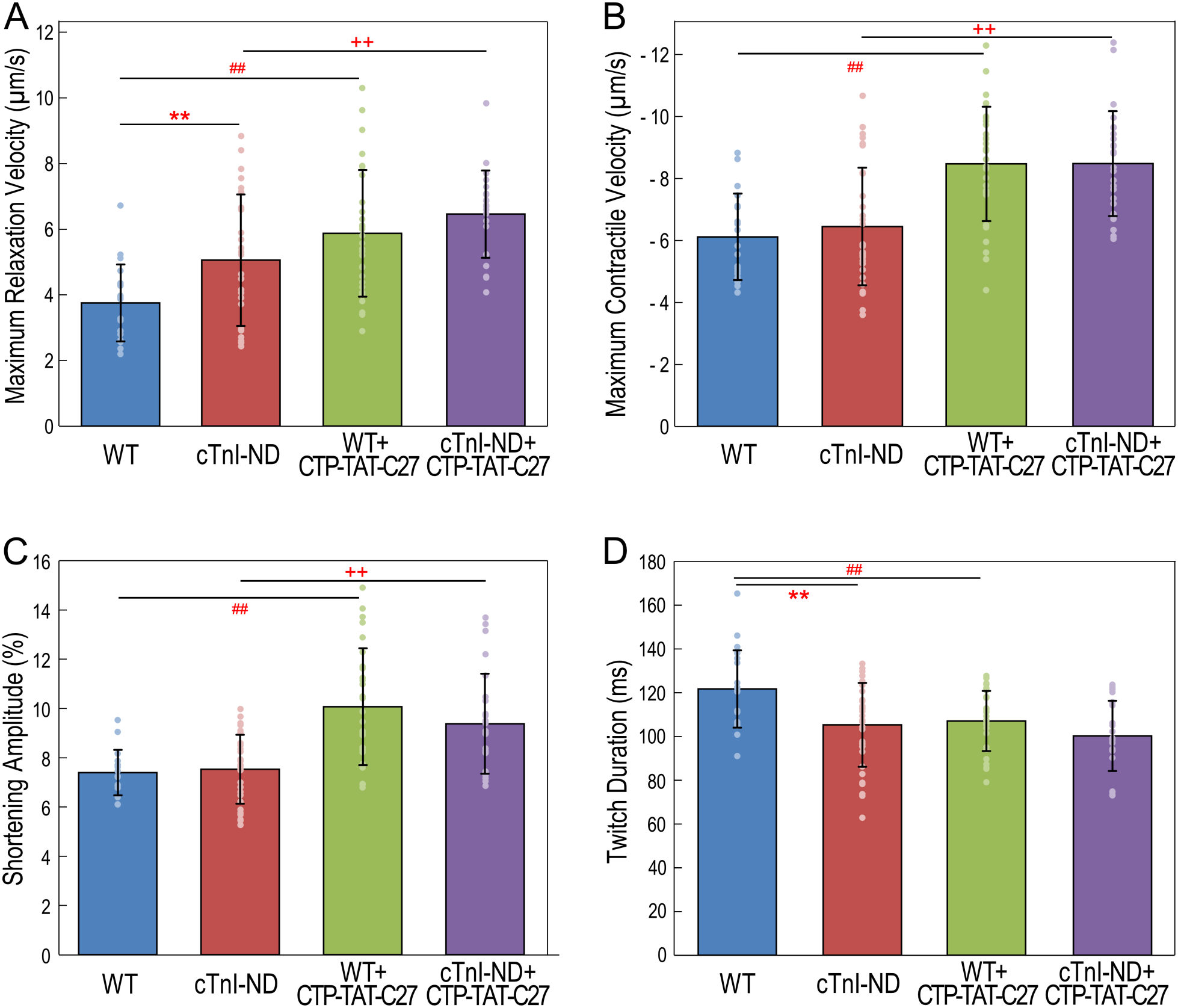
CTP-TAT-C27 peptide and cTnI-ND have similar and partially additive effects on enhancing lusitropy of cardiomyocytes. WT and cTnI-ND mouse cardiomyocytes were compared for maximum relaxation velocity (A), maximum contractile velocity (B), shortening amplitude (C) and twitch duration (D) at 5 Hz with or without 10 µM CTP-TAT-C27 peptide treatment. In the absence of CTP-TAT-C27, cTnI-ND cardiomyocytes showed higher maximum relaxation velocity with shorter twitch duration than WT control without significant difference in maximum contractile velocity or shortening amplitude. CTP-TAT-C27 peptide produced positive effect on maximum relaxation and contractile velocities and shortening amplitude in cTnI-ND and WT cardiomyocytes indicating additive effects whereas had no additive effect on the already shortened twitch duration of cTnI-ND cardiomyocytes. The dots represent data point from individual cardiomyocytes. Data are presented as mean ± SD. \*\**P* < 0.01 for cTnI-ND baseline vs. WT baseline; ^##^*P* < 0.01 for CTP-TAT-C27 peptide-treated WT vs. WT baseline; ^++^*P* < 0.01 for CTP-TAT-C27-treated cTnI-ND vs. cTnI-ND baseline, in Student’s t test.

The treatment with 10 µM CTP-TAT-C27 peptide increased maximum relaxation velocity, maximum contractile velocity and shortening amplitude of both WT and cTnI-ND cardiomyocytes (Fig. 6A-C), indicating additive effects of the two treatments. Notably, while cTnI-ND cardiomyocytes and CTP-TAT-C27 peptide-treated WT cardiomyocytes showed similarly shortened twitch duration, CTP-TAT-C27 peptide-treatment did not further shorten the twitch duration of cTnI-ND cardiomyocytes (Fig. 6D). The results indicate that CTP-TAT-C27 peptide treatment and N-terminal regulation of cTnI have similar and mechanistically additive effects on enhancing cardiomyocyte lusitropy while CTP-TAT-C27 peptide can produce significant secondary enhancement of systolic function. On the other hand, either of them alone can produce the significant shortening of twitch duration to increase ventricular filling and cardiac output.

### 3.7. The CTP-TAT Delivery Tag Has No Effect on Cardiomyocyte Contractility

To validate that the CTP-TAT-C27 peptide imposes cTnI regulation-based physiological effects on the contractility of cardiomyocytes, treatment of WT mouse cardiomyocytes with 10 µM CTP-TAT delivery tag did not produce detectable change in maximum relaxation velocity, maximum contractile velocity, shortening amplitude or twitch duration during 5 Hz contractions (Fig. 7). Together with the observation that the CTP-TAT delivery tag had no effect on resting sarcomere length (Fig. 4A), the data provide a convincing control to validate that the functional effects of CTP-TAT-C27 peptide are specifically from the intrinsic activity of the cTnI-C27 peptide^15,16^.

**Figure 7.**
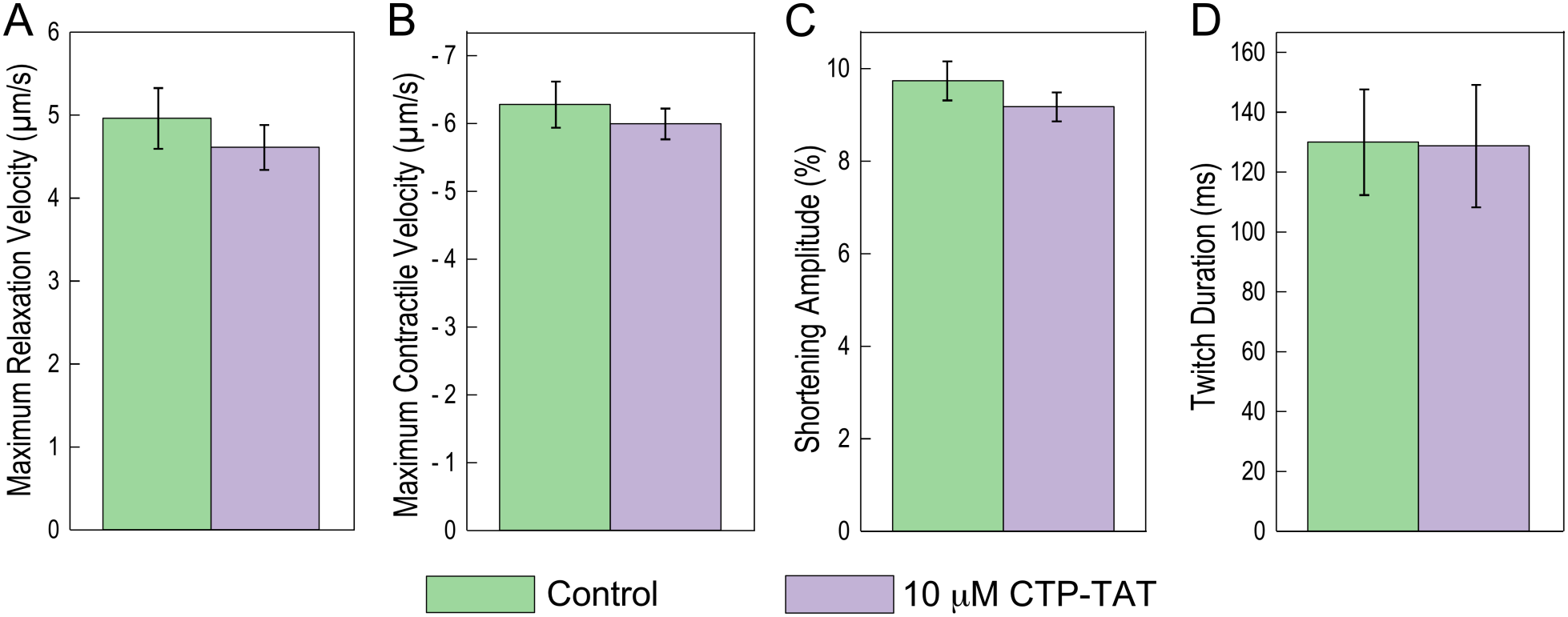
CTP-TAT delivery tag has no effect on cardiomyocyte contractility. Analyses of maximum relaxation velocity (A), maximum contractile velocity (B), shortening amplitude (C), and twitch duration (D) at 5 Hz found that the treatment of WT mouse cardiomyocytes with 10 µM CTP-TAT delivery tag control had no effect on contractility, validating the specific functional effects of CTP-TAT-C27 peptide. Data are presented as mean ± SD.

## 4. Discussion

In the present study, we designed and tested a cell-penetrating construct of the C-terminal end 27 amino acids peptide derived from human cTnI for delivering into cardiomyocyte as a potentially therapeutic reagent. Contractility studies in isolated adult mouse cardiomyocytes demonstrated that CTP-TAT-C27 peptide treatment increased relaxation and contractile velocities and contractile amplitude with shortened twitch duration and relaxation time. Further characterization indicated that enhancing diastolic function is the primary effect of CTP-TAT-C27 peptide treatment, consistent with the primary function of cTnI in line with the Ca^2+^-regulated and β-adrenergic and N-terminal truncation-mediated conformational and functional modulation mechanism. Several new findings are worth discussing.

### 4.1. Effective expression and purification of relatively large recombinant peptide in bacterial culture

The 52 amino acids CTP-TAT-C27 peptide is rather long for a cost-effective chemical synthesis. Our trials on its production in *E. coli* culture showed a very low-level expression similar to cases of many other small peptides, which makes subsequent biochemical purification difficult with very low yield (data not shown). To solve this technical problem, our strategy to produce the CTP-TAT-C27 peptide in bacterial culture in the form of a Zn(II)-binding tagged SUMO fusion protein (Fig. 1A) successfully achieved high level expression and high efficiency one-step Zn(II) affinity column purification. Subsequent SUMO protease cleavage and Zn(II) column separation effectively yielded purified CTP-TAT-C27 peptide for functional studies (Fig. 1B). This approach can be readily used for the preparation of other small peptides for functional studies.

### 4.2. Targeted Enhancement of Cardiomyocyte Lusitropy by CTP-TAT-C27 Peptide

Previous studies have shown that the C-terminal end 27 amino acid peptide of cTnI reduces myofilament Ca^2+^-sensitivity without decreasing maximal force in skinned cardiac muscle strips^16^. The present study further demonstrated that the cTnI-C27 peptide retains the lusitropy-targeted myofilament Ca^2+^-desensitizer activity in the form of CTP-TAT-C27 construct, allowing effective delivery into cardiomyocytes. Contractility analysis in rhythmically beating cardiomyocytes paced at physiologically relevant heart rate showed that treatment with low micromolar extracellular concentrations of CTP-TAT-C27 peptide produces significant effects on increasing in relaxation velocity with shorter relaxation time and twitch duration (Figs. 2 and 3, summarized in Table 1A).

**Table 1.** Interrelationships of the effects of CTP-TAT-C27 Peptide, cTnI-ND and β-Adrenergic Stimulation on Cardiomyocyte Contractility. Paired comparations at various concentrations of isoproterenol stimulation are summarized from data shown in Figs. 2-7. ↑ and ↓ indicate statistically significant increases and decreases, respectively. – indicates no significant change. *P < 0.05; **P < 0.01 in Student’s t test. (A) CTP-TAT-C27 peptide treatment produced significant effects on the contractility of WT mouse cardiomyocytes in the absence of or low isoproterenol treatment, which are diminished at high concentrations of isoproterenol. (B) cTnI-ND cardiomyocytes exhibit higher lusitropy than that of WT cells with positive responses to isoproterenol. (C) CTP-TAT-C27 peptide treatment of cTnI-ND mouse cardiomyocytes had positive effect in the absence of isoproterenol, which was diminished at high concentration of isoproterenol. (D) cTnI-ND mouse cardiomyocytes treated with CTP-TAT-C27 peptide showed higher contractile kinetics than that of CTP-TAT-C27 peptide-treated WT cells at high isoproterenol concentrations.

| **A. Effects of CTP-TAT-C27 Peptide on Contractility of WT Cardiomyocytes** |  |  |  |  |
|  | Isoproterenol Concentration (nM) |  |  |  |
|  | 0 | 3 | 10 | 30 |
|---|---|---|---|---|
| Maximum Relaxation Velocity | ↑** | ↑** | - | - |
| Time to 75% Relaxation | ↓** | ↓* | - | - |
| Maximum Contractile Velocity | ↑** | ↑* | - | - |
| Shortening Amplitude | ↑** | ↑** | ↑** | - |
| Twitch Duration | ↓** | - | - | - |
| **B. Effect of cTnI-ND on Cardiomyocyte Contractility** |  |  |  |  |
|  | Isoproterenol Concentration (nM) |  |  |  |
|  | 0 | 3 | 10 | 30 |
| Maximum Relaxation Velocity | ↑** | - | ↑** | - |
| Time to 75% Relaxation | ↓* | - | ↓** | ↓* |
| Maximum Contractile Velocity | - | ↑** | ↑** | - |
| Shortening Amplitude | - | - | ↑* | - |
| Twitch Duration | ↓** | - | ↓** | ↓* |
| **C. Effects of CTP-TAT-C27 Peptide on cTnI-ND Cardiomyocytes** |  |  |  |  |
|  | Isoproterenol Concentration (nM) |  |  |  |
|  | 0 | 3 | 10 | 30 |
| Maximal Relaxation Velocity | ↑** | - | - | - |
| Time to 75% Relaxation | - | ↓* | ↑* | - |
| Maximal Contraction Velocity | ↑** | - | - | - |
| Shortening Amplitude | ↑** | ↑* | - | - |
| Twitch Duration | - | ↓* | ↑** | ↑* |
| **D. CTP-TAT-C27 Peptide on cTnI-ND have β-adrenergic dependent additive effects on cardiomyocyte contractility** |  |  |  |  |
|  | Isoproterenol Concentration (nM) |  |  |  |
| Parameter | 0 | 3 | 10 | 30 |
| Maximum Relaxation Velocity | - | - | ↑** | ↑* |
| Time to 75% Relaxation | - | - | - | - |
| Maximal Contraction Velocity | - | ↑* | ↑** | ↑* |
| Shortening Amplitude | - | - | - | ↑** |
| Twitch Duration | - | - | - | - |

The effect of CTP-TAT-C27 peptide on improving cardiomyocyte lusitropy is further supported by its effect on elongating the resting sarcomere length (Fig. 4A). CTP-TAT-C27 peptide’s effect on reducing the baseline myofilament activation at the resting [Ca^2+^] concentration ^15,16,26^ demonstrate its myofilament Ca^2+^-desensitizer function on top of the inhibitory regulation by endogenous troponin as a promising therapeutic reagent derived from the physiological function of TnI to primarily target myofilament relaxation.

### 4.3. CTP-TAT-C27 Peptide-Improved Relaxation Results in Stronger Contraction

Although the CTP-TAT-C27 peptide functions as a Ca^2+^-desensitizer and the cTnI-C27 peptide reduces myofilament Ca^2+^ sensitivity in skinned muscle fibers^16^, it did not decrease but increased the contractile velocity and shortening amplitude in beating cardiomyocytes (Figs. 2 and 3). It has been well established that cardiac muscle functions under Frank-Starling law with a positive length-force development response ^30^. Therefore, CTP-TAT-C27 peptide’s effect on increasing myofilament relaxation could logically lead to enhanced subsequent contraction in rhythmically beating cardiomyocytes.

While the isolated adult mouse cardiomyocyte represents an experimental system to study contractility without external load, the effects of CTP-TAT-C27 peptide treatment on increasing diastolic function and elongating resting sarcomere length (Fig. 4) indicate a promising approach to facilitating ventricular filling at the organ level to utilize Frank-Starling mechanism and increase stroke volume. The shorter twitch duration from CTP-TAT-C27 peptide treatment is anticipated to allow more time for ventricular filling, especially at high heart rates, to also contribute to the targeted treatment of diastolic heart failure.

### 4.4. CTP-TAT-C27 peptide acts on the basis of the physiological function of cTnI in modulating cardiomyocyte contractile kinetics

The effects of CTP-TAT-C27 peptide on cardiomyocyte contractility is similar and non-additive to that of isoproterenol treatment (Fig. 5). This observation suggests that the mechanism underlying the effects of CTP-TAT-C27 peptide treatment may involve downstream effectors of β-adrenergic signaling.

One of the myocardial lusitropic effects of β-adrenergic stimulation is PKA-catalyzed phosphorylation of Ser_23/24_ in the N-terminal extension of cTnI^31^. Similar and non-additive to the effect of isoproterenol phosphorylation of Ser_23/24_, restrictive N-terminal deletion of cTnI also enhances cardiac muscle relaxation ^9^. In comparison with WT controls, cTnI-ND transgenic mouse cardiomyocytes showed higher maximal relaxation velocity and shorter twitch duration with no significant effect on contractile parameters (Fig. 6). CTP-TAT-C27 peptide produced positive effect on the relaxation velocity additive to that of cTnI-ND (Fig. 6A) with positive effects on increasing the maximum contractile velocity (Fig. 6B) and shortening amplitude (Fig. 6C) of cTnI-ND cardiomyocytes similar to that of WT control. These features (summarized in Table 1B and 1C) demonstrate higher therapeutic potency of CTP-TAT-C27 peptide than that of cTnI-ND although cTnI-ND seemingly maximized the shortening of twitch duration (Fig. 6D). ATP binding promotes actomyosin crossbridge release^3^. Our previous actomyosin ATPase kinetic study found that cTnI-ND significantly increases the ATP binding rate of mouse cardiac myofibrils at low Ca^2+^ concentrations^32^,consistent with the target effect of cTnI-ND and CTP-TAT-C27 peptide on myofilament relaxation kinetics.

Since deletion of the N-terminal extension of cTnI modulates the conformation and function of cTnI backbone ^29^ including the C-terminal end segment^14^, the new data support a hypothesis that the CTP-TAT-C27 peptide delivered into cardiomyocytes (or the cTnI-C27 peptide added to skinned cardiac muscle strips^15,16^) functions by enhancing the C-terminal C27 segment in endogenous cTnI that is under the regulation of cytosolic Ca^2+^, β-adrenergic signaling or restrictive N-terminal truncation. Our previous molecular docking analysis suggested two possible docking sites of cTnI-C27 peptide on tropomyosin at Glu_163-164_ and Cys_190_ ^16^, which are not the same as the interaction sites of the C-terminal mobile domain of TnI in myofilament on tropomyosin observed in cryo-electron microscopic studies^6,33,34^ or on actin predicted by computational modeling^35^. Therefore, a hypothesis is that the isolated cTnI-C27 peptide binds tropomyosin to prime the thin filament and increase the effectiveness of the Ca^2+^-regulated inhibitory regulatory effect of the C27 segment in endogenous cTnI ^11^. Further studies are merited to investigate this mechanism.

### 4.5. Translation of the CTP-TAT-C27 Peptide Approach into a Lusitropy-Targeted Treatment

Diastolic dysfunction of cardiac muscle impairs myocardial relaxation and ventricular filling, causing diastolic heart failure, i.e., HFpEF. The ability of CTP-TAT-C27 peptide to enhance lusitropy of cardiomyocyte provides a direct correction of cardiac diastolic dysfunction. The subsequential effects on improving inotropy and preserved inotropic effect of β-adrenergic stimulation make this novel reagent a promising therapeutic approach to targeting myofilament lusitropy and treating HFpEF.

Peptides are at the cutting edge of contemporary research for new potent, selective, and safe therapeutical agents, providing a unique class of pharmaceutical compounds for solutions to challenges that traditional small molecules often cannot address^36^. As an effector domain of an intrinsic signaling molecule cTnI, the cTnI-C27 peptide presents an opportunity for therapeutic intervention that targets physiological mechanisms. In contrast to viral gene delivery, the CTP-TAT-C27 peptide provides a safer approach for intracellular delivery. Organ and animal level investigations are the next to develop it into clinical applications.

## Acknowledgement

None

